# Long-read genome assembly and annotation of the European larch *Larix decidua*

**DOI:** 10.64898/2026.12.15.770732

**Authors:** Damien D. Hinsinger, Aurélie Berard, Isabelle Le Clainche, Yasmine Echarafi, Aurélie Canaguier, Vanina Benoit, Luc Pâques, Benjamin Istace, Frédérick Gavory, Jean-Marc Aury, Patricia Faivre-Rampant

**Affiliations:** Université Paris-Saclay, Centre INRAE Île-de-France Versailles-Saclay, EPGV, Evry, 91057, France; INRAE, ONF, BioForA, 2163 avenue de la Pomme de Pin, 45075 Orléans, France; Génomique Métabolique, Genoscope, Institut François Jacob, Commissariat à l’Energie Atomique (CEA), CNRS, Université Evry, Université Paris-Saclay, Evry, France

## Abstract

European larch (*Larix decidua* Mill.) is a widespread conifer of the mountains of central and eastern Europe. We sequenced one individual with PacBio HiFi long reads (314 Gb from three SMRT cells) and assembled its nuclear genome into 1,044 contigs spanning 11.0 Gb, with a contig N50 of 71.7 Mb. The assembly contains 94.8% of the expected single-copy orthologs and has a consensus quality value of 69.4. We also assembled the plastid genome (122,539 bp) and part of the mitochondrial genome (4.9 Mb in five contigs). Repeats were annotated and masked (74.5% of the genome). Gene prediction combined RNA-seq data from *L. decidua* and related *Larix* species with protein homology evidence and produced 41,713 protein-coding genes (50,404 transcripts), 88% of whose transcripts carry a functional annotation. Reads, assemblies, annotations and quality-control tables are available in public repositories and can be reused for population genomics, comparative genomics and studies of conservation and breeding in larch.

## Background & Summary

European larch (*Larix decidua* Mill.) is a long-lived, fast-growing conifer native to the mountains of central and eastern Europe, where it occupies open forests and upper-elevation habitats. Its ecological role as a pioneer following disturbance, adaptation to cold continental climates, and durable timber have made it important both ecologically and silviculturally^1^. Despite this importance, genomic resources for the genus remain uneven across species: reference genomes and genome-scale analyses have advanced for Siberian and Japanese larch^2–5^, while available work on *L. decidua* has included population-genetic marker development, studies of genetic structure, low-coverage short-read sequencing for repeat profiling and plastome sequencing^6–9^.

Conifer genome assembly remains challenging because these genomes are exceptionally large, repeat-rich, and often heterozygous, all of which can limit assembly continuity and complicate genome representation^4,5^. Conifer genomes are among the largest of the plant kingdom, as illustrated by the 20-Gb genome of Norway spruce^10^ and the sugar pine megagenome^11^. Long-read sequencing has improved contiguity in conifers, including a Japanese larch assembly with a reported contig N50 of 16.0 Mb using HiFi reads; however, assemblies vary in their sequencing technology, scope, and quality metrics, so comparisons should be made cautiously^5^.

Here we describe the genome assembly and annotation of a single *L. decidua* individual (F118-85-38). The dataset comprises (i) PacBio HiFi reads (314 Gb from three SMRT cells, about 29× coverage of the assembly); (ii) a contig-level assembly of the nuclear genome (11.0 Gb in 1,044 contigs, contig N50 of 71.7 Mb) produced with hifiasm, followed by decontamination and purging of haplotigs; (iii) assemblies of the plastid genome (122,539 bp) and of part of the mitochondrial genome (4.9 Mb in five contigs); (iv) a species-specific repeat library and a soft-masked version of the assembly; (v) a gene annotation (41,713 genes, 50,404 transcripts) produced with BRAKER3 from public RNA-seq data of *L. decidua* and related *Larix* species and from protein homology evidence; and (vi) a functional annotation of the predicted proteins. Telomeric repeats were located at the ends of 46 contigs. A short overview of the distribution of genes along the assembly, including tandem arrays of near-identical genes, is also given. These data were generated to support population genomics, comparative genomics, and conservation and breeding studies of larch; the quality of each component is documented in the Technical Validation.

## Methods

### Plant material and DNA isolation

We chose to assemble the genome of the individual *L. decidua* F118-85-38, from the INRAE nursery European larch family 3001.F.1118 (clone 85-38). This family derived from a controlled cross between clones 3001.C.00104 and 3001.C.00106 (bot from sudetica origins). Young needles were sampled from the INRAE Orléans nursery, immediately flash frozen and kept at −80 °C until DNA extraction. DNA was extracted from approximately 1 g of frozen needles using the QIAGEN 100/G kit, following manufacturer’s instructions. After isolation, DNA purity and integrity were assessed using the FemtoPulse (Agilent, Santa Clara, CA, USA) platform, which showed a mean DNA fragment size of ∼36 kb, and DNA yield was measured with the Qubit 3.0 Fluorometer (Invitrogen, Thermo Fisher Scientific, Waltham, Mass., USA). Short fragments were then eliminated by selective precipitation using the Circulomics SRE-XL kit (Pacific Biosciences, Menlo Park, CA, USA), and integrity was assessed again with a FemtoPulse electrophoresis.

### PacBio HiFi sequencing

PacBio HiFi long reads were generated on the Revio instrument, following manufacturer’s instructions. Briefly, DNA was sheared to ∼20 kb using a Megaruptor v4 (Diagenode, Liège, Belgium) with pre-configured program ‘prg27’, and a barcoded library was built using the SMRTbell prep kit v3.0 (Pacific Biosciences, Menlo Park, CA, USA), then sequenced on three SMRT Cells (PacBio, Menlo Park CA, USA) for 24 hours. HiFi consensus reads were generated on the instrument (SmartLink v13.3.0.253824).

### Genome assembly and decontamination

The genome was assembled using the Genoscope GALOP pipeline^12^ (https://workflowhub.eu/workflows/1200). Briefly, raw PacBio HiFi reads were assembled using hifiasm v0.21.0-r686^13^, and we obtained 4,921 contigs with an N50 of 64Mb for a cumulative size of 11.9Gb. The assembly was then screened for contamination with Petra^14^, which predicts genes on each contig, aligns the predicted proteins to the NCBI NR database with DIAMOND, and gives each contig a taxonomy by majority vote over its aligned genes. Contigs assigned to non-eukaryotic lineages were removed, and GC content and read coverage were used as supporting evidence to remove 183 bacterial contigs totalling 7.5Mb and 1 archea contig with a size of 23kb. Remaining allelic duplications were removed using purge_dups v1.2.5^15^ with default parameters and the proposed cutoffs, which led to the removal of 3,706 sequences with a total size of 915Mb.

### Assessment of assembly quality

Assembly completeness was assessed with BUSCO v6.0.0^16^ in genome mode against the embryophyta_odb12 dataset (2,026 conserved orthologs), with miniprot v0.18-r281^17^ as gene predictor. Consensus quality (QV) and k-mer completeness were estimated with Merqury^18^ from k-mer counts of the HiFi reads (31bp), and the k-mer spectra of the reads were compared with those of the assembly with KAT^19^. Telomeric repeats (TTTAGGG, the canonical plant telomere repeat) were searched at high density with quarTeT v1.2.5r4^20^. Assembly statistics (number of contigs, N50, L50, N90, L90, auN, longest contig and total ungapped length) were computed from the contig sequences with a custom script, in the same way for the published assemblies of *L. kaempferi* (LKA_r1.0^5^, assembly GCA_027924585.1) and *L. occidentalis* (VpLarOcci1_p1.1, assembly GCA_054347415.1).

### Organelle genome assembly and annotation

The plastid and mitochondrial genomes were assembled from HiFi reads produced on the most productive SMRT cell (DQT_DG_AAAG_1_EA173824.BC2031) using Oatk^21^ and the angiosperm_mito and angiosperm_pltd databases, respectively. The plastome was annotated with GeSeq^22^ (Chloë, HMMER, BLAT^23^, ARAGORN^24^ and tRNAscan-SE^25^), and the annotation was cross-validated against the Oatk profile-HMM hits; the assembly was compared with the European larch reference plastome^9^. Mitochondrial genes were annotated by combining Oatk HMM searches with GeSeq (BLAT against NC_039746.1 – *Pinus taeda*, ARAGORN and tRNAscan-SE); a gene was considered near-complete when at least 95% of the reference sequence was covered. Plastid-derived sequences in the mitochondrial assembly were identified from exact 31-mer matches to the plastome.

### Repeat annotation and masking

A species-specific repeat library was built de novo from the whole assembly (11.0 Gb) with RepeatModeler v2.0.9^26^ (RMBlast v2.17.1+; LTR structural module enabled, using GenomeTools v1.6.4^27^ and LTR_retriever v2.9.0^28^). The assembly was soft-masked with RepeatMasker v4.2.4^29^ using this library only.

### Protein and RNA-seq evidence

Protein homology evidence used in BRAKER3 consisted of the 63,137 protein sequences (21,549 loci, including isoforms) annotated on the *Pinus longaeva* assembly BCP1.0 (GCA_056508025.1; annotation submitted by the Vaughn Jordan Foundation, released on 1 April 2026)^30^, retrieved with NCBI Datasets v18.4.0^31^ in October 2026.

No RNA-seq data from the sequenced individual were available. We therefore used 29 publicly available paired-end Illumina RNA-seq runs [697.5 million read pairs; Supplementary Table 1; 2 × 150 or 2 × 151 bp (16 of the 29 runs), except for *L. laricina*: 2 × 75 bp], selected to limit data volume while covering tissues and conditions. For *L. decidua* (12 runs, about 244 million read pairs), eight runs came from the bark experiment of PRJNA809546^32^ on *Phytophthora ramorum*-inoculated and control plants, with one run for each combination of treatment and time (1, 3, 10 and 25 days post-inoculation); four further runs (PRJNA1021755, three runs; PRJNA726756, one run) have no tissue documented in the SRA metadata. To broaden tissue coverage, we added runs from related species: *L. kaempferi* (needle, phloem and xylem, PRJNA723483; healthy needle and stem, PRJNA1377900; embryogenic and non-embryogenic calli, PRJNA884809; seven runs), *L. laricina* (needles at time points of needle shedding, PRJNA612058; two runs), *L. potaninii var. chinensis* (buds, PRJNA994310; two runs) and *Larix* sp. (six control runs, PRJNA1327808 and PRJNA1327814, whose sample names indicate needle, root and stem). Reads were used as deposited (no additional trimming) and aligned to the unmasked assembly with HISAT2 v2.2.1^33^ (`--dta`, otherwise default parameters, including a maximum intron length of 500,000 bp), then sorted and indexed with SAMtools v1.13^34^.

### Gene prediction

Genes were first predicted ab initio with Helixer v0.3.3^35^, using the land_plant model (land_plant_v0.3_a_0080), on the unmasked assembly with default parameters, on an NVIDIA A100 80 GB GPU. These predictions were evaluated (see Technical Validation) but not retained.

Genes were predicted with BRAKER v3.0.8^36^ in a Singularity image built on 2 October 2026 from teambraker/braker3:latest, in ETP mode, combining the 29 alignments (`--bam`) and the protein set (`--prot_seq`) with the soft-masked assembly (`--softmasking`), using 32 threads, otherwise default parameters, and GFF3 output (`--gff3`). Helixer predictions were not provided to BRAKER3. In this mode, transcripts were assembled from each alignment with StringTie v2.2.1^37^, coding regions in the merged transcripts were identified with GeneMarkS-T, protein-derived hints were generated with ProtHint v2.6.0^38^, and GeneMark-ETP^39^ was trained and run on the combined evidence (masking penalty selected automatically: 0.04). AUGUSTUS v3.5.0^40^ was then trained and run on 6,296 overlapping chunks of 2.5 Mb (500-kb overlap) with the extrinsic evidence (configuration file etp.cfg, `--alternatives-from-evidence=true`, UTR prediction off), and the GeneMark-ETP and AUGUSTUS predictions were combined with TSEBRA^41^ to obtain the final gene set. GeneMark-ETP and TSEBRA are those bundled in the container.

### Functional annotation

The 50,404 predicted protein sequences (all isoforms of the 41,713 genes) were annotated with three complementary approaches, after removal of stop-codon characters from the sequences.

Sequences were searched against UniProtKB/Swiss-Prot^42^ (release 2026_03 of 2 September 2026, 575,748 sequences; downloaded on 16 October 2026) with DIAMOND v2.0.15^43^ (blastp, `--sensitive`, e-value ≤ 1e-5, up to five hits per query).

eggNOG-mapper v2.1.12^44^ was run in DIAMOND mode (DIAMOND v2.1.8, bundled in the container) against the eggNOG database v5.0.2^45^, with the taxonomic scope restricted to Viridiplantae and GO terms transferred only from experimentally supported annotations (`--go_evidence non-electronic`).

InterProScan v5.73-104.0^46^ (InterPro release 104.0^47^) was run locally, with the pre-calculated match lookup disabled and with GO term and pathway annotation, against the member databases AntiFam 8.0, CDD 3.21, Coils 2.2.1, FunFam 4.3.0, Gene3D 4.3.0, Hamap 2023_05, MobiDBLite 4.0, NCBIfam 17.0, PANTHER 19.0, Pfam 37.2, Phobius 1.01, PIRSF 3.10, PIRSR 2023_05, PRINTS 42.0, ProSite 2023_05, SFLD 4, SignalP 4.1, SMART 9.0, SUPERFAMILY 1.75 and TMHMM 2.0c.

The three sets of results were merged for each transcript with a custom Python script. The product name was taken from the best Swiss-Prot hit when its e-value was ≤ 1e-10 and it covered at least 50% of both the query and the subject, otherwise from the eggNOG-mapper description, otherwise from the InterPro entry name, and otherwise set to “hypothetical protein”. The gene name was taken from the eggNOG-mapper preferred name or, failing that, from the Swiss-Prot gene name. GO terms from eggNOG-mapper (experimentally supported annotations only) and from InterProScan (InterPro-to-GO mapping) were combined, and annotations were added as attributes to the mRNA features of the GFF3 file. A gene was considered annotated when at least one of its transcripts was.

### Annotation statistics and quality assessment

Gene model statistics were computed with AGAT v1.4.0^48^ (agat_sp_statistics.pl, with the assembly length provided to compute genome coverage) on the longest isoform of each BRAKER3 gene (agat_sp_keep_longest_isoform.pl). Completeness was assessed with BUSCO v6.0.0 (hmmsearch 3.4) against embryophyta_odb12 (2,026 BUSCOs; created 2026-05-22), in genome mode with miniprot v0.18-r281 for the assembly and in protein mode for the predicted proteomes, after removal of stop-codon characters. The fraction of CDS bases lying within annotated repeats (RepeatMasker output) was computed for each gene with a custom Python script. Introns of the longest-isoform gene set were compared, at exact coordinates, with the intron hints generated by BRAKER3 from RNA-seq and protein alignments (custom script); as these hints were also used to guide the prediction, this comparison measures evidence support, not independent validation.

### Gene distribution along the assembly

Gene positions were taken from the BRAKER3 annotation (one record per gene) and contig lengths from the assembly. The assembly was divided into non-overlapping windows of 1 Mb (complete windows only: 10,798 windows, 98.1% of the assembly) and each gene was assigned to the window containing its midpoint. The evenness of gene counts was assessed with the index of dispersion (variance/mean, equal to 1 for a Poisson distribution) and the Lorenz curve of the cumulative share of genes against the cumulative share of the genome, and the fraction of each window covered by annotated repeats (union of the RepeatMasker annotations) was related to its gene count with Spearman’s rank correlation. Gene islands were defined as runs of at least two consecutive windows on the same contig, each containing at least twice the mean number of genes per window (≥ 8 genes, for a mean of 3.80); a stricter set used three times the mean (≥ 12 genes). Product names from the functional annotation were reduced to family names (lower case, without “putative”/”probable” and trailing numbers); an island was called dominated by one family when at least five of its genes, and at least half of its genes with an informative product (other than “hypothetical protein”), shared the same family name, and this was compared with 1,000 random draws of as many genes as each island from all genes of the assembly. The coding sequences of the 118 genes of the island on Contig_99 (positions 1–3,000,000) were extracted from the BRAKER3 annotation, and the 115 genes annotated as germin-like proteins were compared pairwise with a banded global alignment (match +1, mismatch −1, gap −2); identity was the number of identical columns divided by the number of columns in which both sequences have a base. Genes were clustered at 99% identity by single linkage, and the association between identity and the distance between gene midpoints was measured with Spearman’s rank correlation. In Figure 1b each gene pair is drawn at the midpoint between the two genes, at a height proportional to the distance between them (as in Hi-C maps).

**Figure 1.**
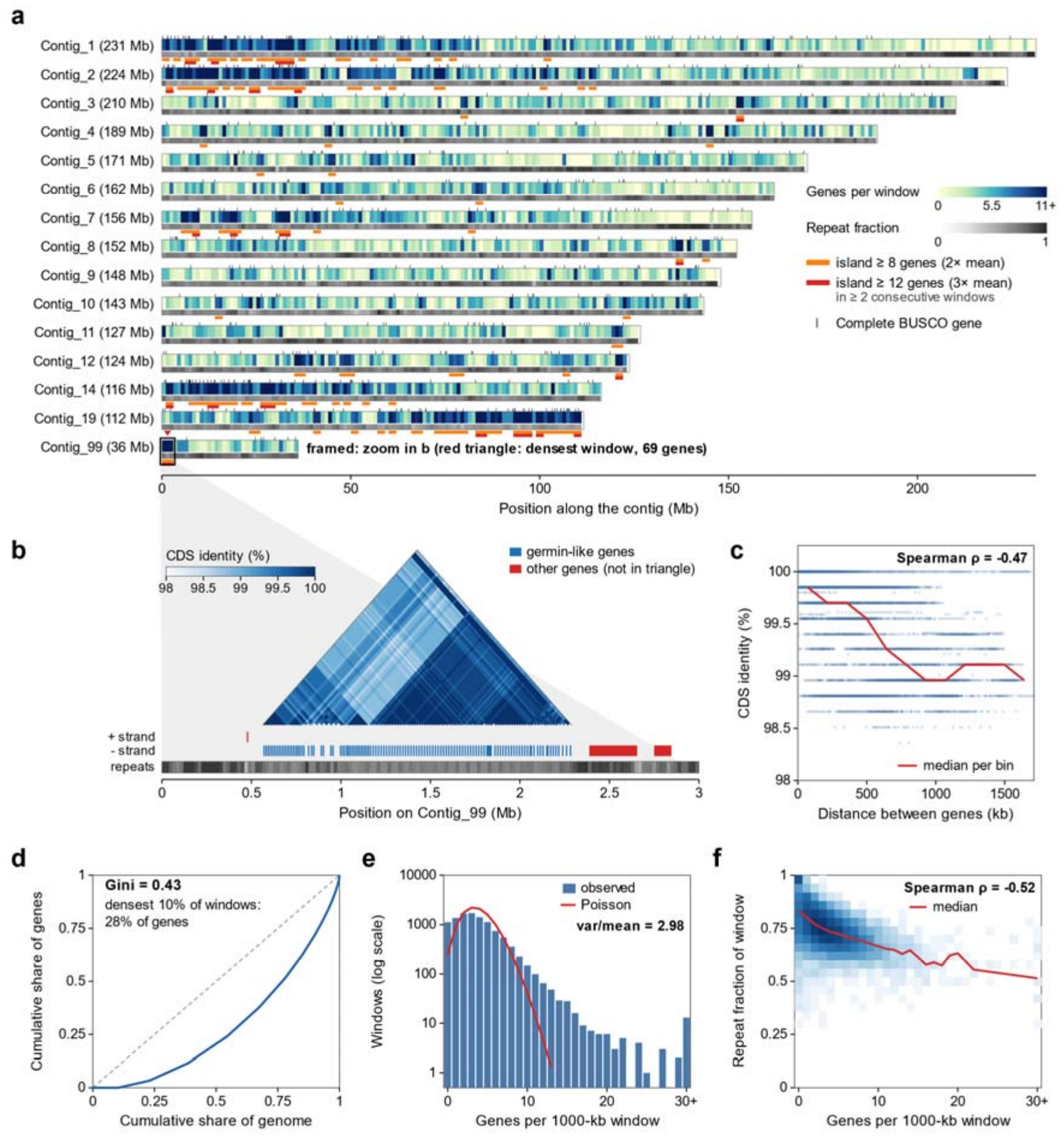
Distribution of genes along the *L. decidua* assembly and structure of the densest island. (a) Gene density (colour; genes per 1-Mb window, scale capped at 11) and repeat fraction (grey) along the 12 longest contigs and Contig_14, Contig_19 and Contig_99. Orange and red bars mark gene islands (at least two consecutive windows with at least 2× and 3× the mean number of genes per window, i.e. ≥ 8 and ≥ 12 genes); ticks above the contigs are Complete BUSCO genes; the red triangle marks the densest window (69 genes). The frame shows the island zoomed in (b), linked by the grey wedge. (b) Pairwise nucleotide identity of the coding sequences of the 115 germin-like genes of the island on Contig_99 (positions 1–3,000,000; array of 1.71 Mb, all genes on the minus strand): each pair is drawn at the midpoint between the two genes, at a height proportional to their distance (colour scale from 98 to 100% identity); the gene map (strand rows; red: the three other genes) and the repeat density (grey) share the same coordinates. (c) Identity of each gene pair against the distance between the two genes; the red line is the median per distance bin (Spearman ρ = −0.47). (d) Lorenz curve of gene concentration over 10,798 windows (dashed line: even distribution; Gini coefficient 0.43). (e) Number of windows by number of genes (log scale; last bin pools ≥ 30) against a Poisson distribution of the same mean (variance/mean = 2.98). (f) Number of genes against repeat fraction per window (darker: more windows, log scale); the red line is the median repeat fraction per gene count (Spearman ρ = −0.52).

## Data Records

All data have been deposited in public repositories (Table 1). The PacBio HiFi reads^49^, the nuclear genome assembly and the organelle genome assemblies^50^ are available at the European Nucleotide Archive (ENA) under the study accession PRJEB131294. The repeat library and annotation, the gene and functional annotations and the quality-control tables^51^ are available at recherche.data.gouv.fr (https://doi.org/10.57745/MTCJXD). The 29 public RNA-seq runs used as evidence and the *Pinus longaeva* protein set are listed in Supplementary Table 1 and cited in the Methods.

**Table 1.**
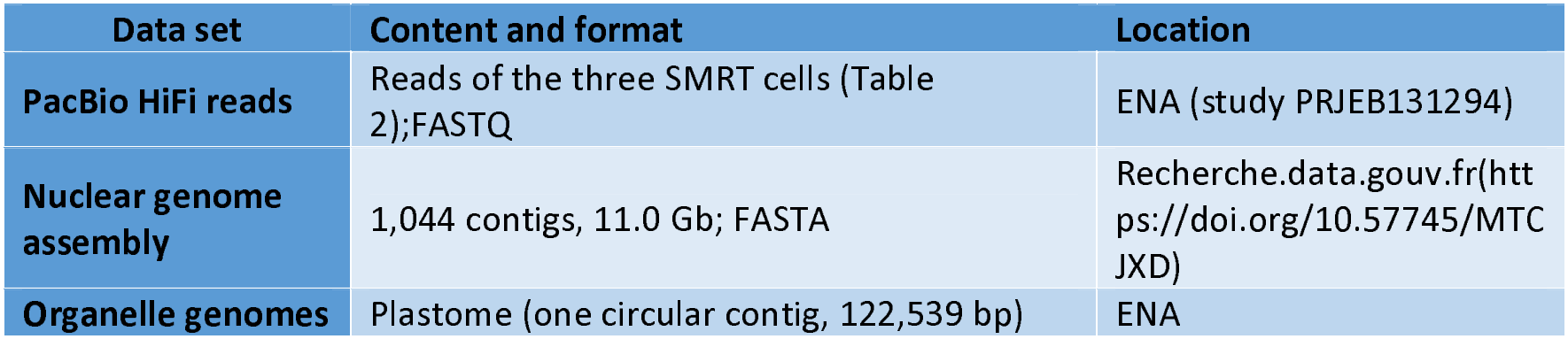
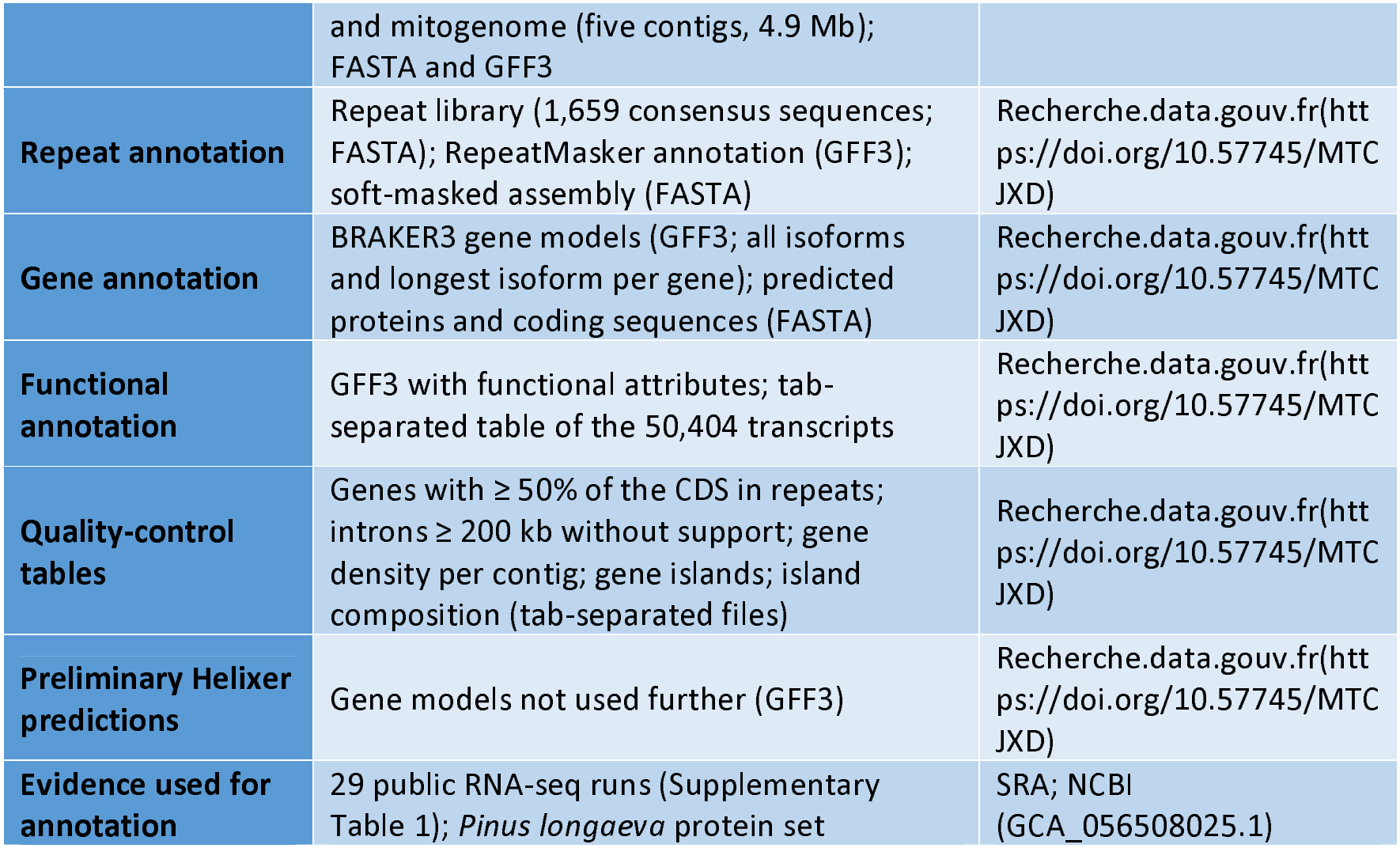
Data records associated with this study.

| **Data set** | **Content and format** | **Location** |
|---|---|---|
| **PacBio HiFi reads** | Reads of the three SMRT cells (Table 2);FASTQ | ENA (study PRJEB131294) |
| **Nuclear genome assembly** | 1,044 contigs, 11.0 Gb; FASTA | Recherche.data.gouv.fr(https://doi.org/10.57745/MTCJXD) |
| **Organelle genomes** | Plastome (one circular contig, 122,539 bp) and mitogenome (five contigs, 4.9 Mb); FASTA and GFF3 | ENA |
| **Repeat annotation** | Repeat library (1,659 consensus sequences; FASTA); RepeatMasker annotation (GFF3); soft-masked assembly (FASTA) | Recherche.data.gouv.fr(https://doi.org/10.57745/MTCJXD) |
| **Gene annotation** | BRAKER3 gene models (GFF3; all isoforms and longest isoform per gene); predicted proteins and coding sequences (FASTA) | Recherche.data.gouv.fr(https://doi.org/10.57745/MTCJXD) |
| **Functional annotation** | GFF3 with functional attributes; tab-separated table of the 50,404 transcripts | Recherche.data.gouv.fr(https://doi.org/10.57745/MTCJXD) |
| **Quality-control tables** | Genes with ≥ 50% of the CDS in repeats; introns ≥ 200 kb without support; gene density per contig; gene islands; island composition (tab-separated files) | Recherche.data.gouv.fr(https://doi.org/10.57745/MTCJXD) |
| **Preliminary Helixer predictions** | Gene models not used further (GFF3) | Recherche.data.gouv.fr(https://doi.org/10.57745/MTCJXD) |
| **Evidence used for annotation** | 29 public RNA-seq runs (Supplementary Table 1); *Pinus longaeva* protein set | SRA; NCBI (GCA_056508025.1) |

The functional annotation table has one row per transcript and the columns: transcript, gene, name (gene name), product, product_source (origin of the product name: Swiss-Prot, eggNOG, InterPro or none), swissprot_acc, swissprot_pident and swissprot_evalue (best Swiss-Prot hit passing the thresholds), eggnog_description, eggnog_preferred_name, cog_category, GO_terms, EC, KEGG_ko, KEGG_pathway, Pfam, InterPro and annotated (yes when at least one functional annotation was found). The quality-control tables contain: for the genes with at least 50% of their CDS in repeats, gene, transcript, contig, cds_pieces (number of CDS segments), cds_bp and fraction_cds_in_repeats; for the introns of at least 200 kb without support, gene, transcript, contig, start, end, length, strand, reads_E and prot_P (numbers of RNA-seq and protein intron hints matching the intron, both zero); for each contig, its length, number of genes, genes per Mb, bases covered by genes and by CDS (with percentages), mean gene length, median intergenic distance and longest gene-free stretch; for each gene island, the set (A, at least 8 genes per 1-Mb window; B, at least 12), coordinates, number of windows, length, number of genes, genes per Mb, mean repeat fraction, maximum number of genes in a window and, for set A, whether it contains an island of set B; and, for each island, its numbers of genes with a hypothetical or an informative product, the most frequent product family, its number of genes and share, the number of families and whether the island is dominated by one family (at least five genes and at least half of the genes with an informative product).

## Data Overview

The 41,713 genes lie on 372 of the 1,044 contigs; the 672 contigs without any gene total 168.7 Mb (1.5% of the assembly), and the mean gene density is 3.79 genes per Mb (Figure 1a). The number of genes per 1-Mb window is more variable than expected for a Poisson distribution (variance/mean = 2.98; Figure 1d,e) and decreases with the repeat content of the window (Spearman ρ = −0.52; Figure 1f). We identified 198 gene islands (at least two consecutive windows with at least twice the mean number of genes, i.e. ≥ 8 genes per Mb), which cover 5.0% of the windows and contain 15.5% of the genes (Figure 1a). The densest window (69 genes) lies in an array of 115 genes annotated as germin-like proteins on Contig_99 (1.71 Mb, all genes on the minus strand), whose coding sequences are nearly identical (31 distinct sequences; median pairwise identity 99.4%; Figure 1b,c), and a single gene family dominates 46 of the 198 islands. Such arrays may reflect tandem duplication, or assembly or annotation artefacts; the genes concerned can be identified from the quality-control tables (Table 1), so that users can take them into account.

## Technical Validation

### Sequencing data

The three SMRT cells produced 24.9 million HiFi reads and 314.4 Gb of HiFi bases (Table 2), i.e. about 29× coverage of the 11.0-Gb assembly. The mean HiFi read length was 12.3–13.0 kb (read N50 of 14.1–14.6 kb) and the mean read quality was 38.6–39.0 (Phred scale).

**Table 2.** Characteristics of the PacBio HiFi reads produced in this study (one column per SMRT cell).

|  | **DQT_DG_AAAG_1_EA208189.BC2031** | **DQT_DG_AAAG_1_EA208190.BC2031** | **DQT_DG_AAAG_1_EA173824.BC2031** |
|---|---|---|---|
| **HiFi reads** | 7,993,964 | 8,357,103 | 8,594,554 |
| **HiFi bases** | 99,302,276,857 | 103,161,244,726 | 111,985,805,143 |
| **HiFi reads %** | 81.82 | 83.27 | 85.39 |
| **HiFi bases %** | 78.33 | 80.07 | 82.93 |
| **Mean quality** | 38.60 | 38.67 | 38.97 |
| **Median HiFi quality** | 35 | 35 | 37 |
| **Fail bases** | 27,468,717,026 | 25,681,901,997 | 23,044,565,098 |
| **Fail reads** | 1,776,516 | 1,679,052 | 1,470,666 |
| **Mean read length (bp)** | 12,422 | 12,344 | 13,030 |
| **Median read length (bp)** | 12,356 | 12,286 | 12,877 |
| **Maximum read length (bp)** | 43,595 | 44,488 | 54,951 |
| **Reads > 10 kb** | 5,490,740 | 5,680,033 | 6,266,480 |
| **Reads > 30 kb** | 646 | 733 | 1,081 |
| **Reads > 50 kb** | - | - | 1 |
| **GC %** | 38.07 | 38.00 | 38.07 |
| **Read N50 (bp)** | 14,168 | 14,144 | 14,610 |

### Genome assembly

From the initial assembly comprising 4,911 contigs, 1 (23,534 bp) and 183 contigs (7.5 Mb, N50=43,315 bp) were excluded as archaeal and bacterial contaminants, respectively. Finally, 3,706 contigs (915.59 Mb ; N50=1.96 Mb) of haplotypic duplication were removed. The assembly spans 11.0 Gb in 1,044 contig, with a contig N50 of 71.7 Mb, an L50 of 49 and a longest contig of 231.4 Mb (Table 3). Its length is within the range of genome size estimates reported for *L. decidua* (9.7–13 Gb)^8^. Its contiguity is higher than that of the *L. kaempferi* assembly (contig N50 of 16.0 Mb) and lower than that of the *L. occidentalis* assembly (145.7 Mb), which have different sequencing technologies and quality metrics (Table 3).

**Table 3.** Characteristics of the assembled contigs for *L. decidua*, as well as for selected *Larix* genomes for comparison purposes.

|  | **L. decidua INRAE** | **L. kaempferi LKA_r1.0** | **L. occidentalis VpLarOcci1_p1.1** |
|---|---|---|---|
| **Contigs L50** | 49 | 244 | 23 |
| **Contigs L90** | 170 | 950 | 92 |
| **Contigs N50 (Mb)** | 71.69 | 15.95 | 145.7 |
| **Contigs N90 (Mb)** | 16.93 | 3.07 | 30.67 |
| **Contigs auN (Mb)** | 81.49 | 20.69 | 178.07 |
| **Longest contig (Mb)** | 231.39 | 83.70 | 417.12 |
| **Contigs count** | 1,044 | 4,655 | 1,858 |
| **Total ungapped length (Gb)** | 11.005 | 13.5 | 11.9 |

Assemblies: *L. decidua*, this study; *L. kaempferi*, LKA\_r1.0 (assembly GCA\_027924585.1)<sup>5</sup>; *L. occidentalis*, VpLarOcci1\_p1.1 (assembly GCA\_054347415.1). Statistics were computed in the same way for the three assemblies (Methods).

BUSCO analysis in genome mode (embryophyta_odb12, 2,026 conserved orthologs) retrieved 94.8% of the searched genes completely (87.6% as single-copy genes, 7.3% as duplicated), 1.4% as fragmented and 3.8% as missing. Merqury inferred a QV score of 69.42, and a completeness of 73.55%. A visual inspection of the KAT graph showed that half of heterozygous k-mers were missing from the final assembly, confirming the quality of haplotigs purge (Figure 2). Canonical plant telomeric repeats were detected at both ends of five contigs and at one end of 41 additional contigs.

**Figure 2.**
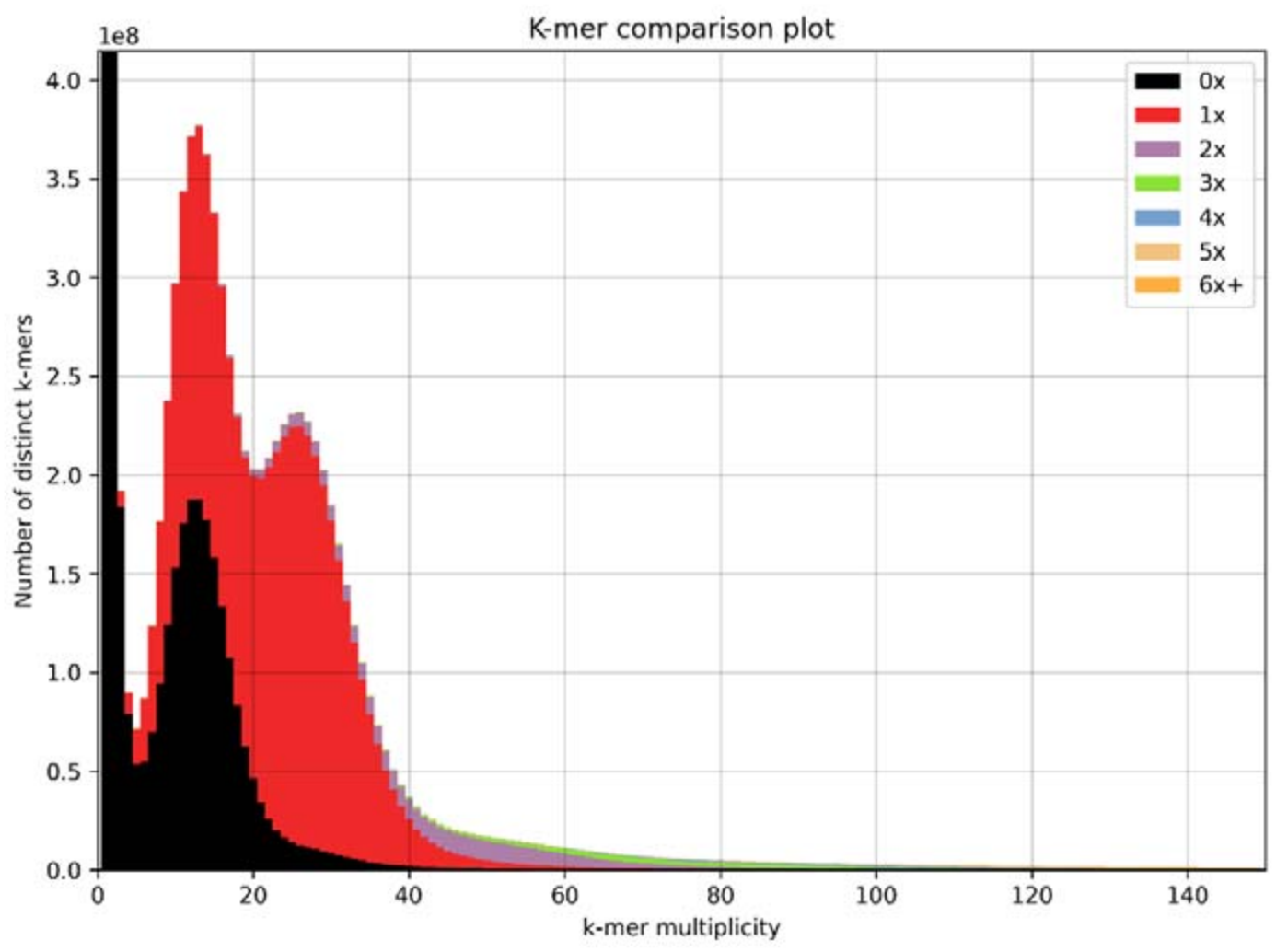
k-mer multiplicity of the L. decidua read set, colored by number of occurrence in the assembled genome.

### Organelle genomes

The plastid assembly consisted of a single circular contig (ctg000001c) of 122,539 bp with a GC content of 38.75%. It was resolved as a four-unitig path through the assembly graph at a mean coverage of ∼10,900× (Oatk weighted length/length). Its size differs by only 65 bp from the European larch reference plastome^9^. As in other Pinaceae, the canonical large inverted repeat is absent. Instead, a short 436-bp inverted repeat (positions 580–1,015 and 66,596–67,031) containing trnI-CAU separates a large single-copy region of 65,580 bp from a small single-copy region of 56,087 bp. This repeat length is identical to the 436 bp previously reported for *L. decidua*^9^. The annotation identified 107 unique genes: 71 protein-coding genes, 32 tRNA genes and four single-copy rRNA genes (rrn16, rrn23, rrn4.5 and rrn5). Features typical of gymnosperm plastomes were recovered,

like the light-independent protochlorophyllide reductase genes chlB, chlL and chlN, the gymnosperm-specific trnP-GGG and trnR-CCG, the trans-spliced rps12, as well as four genes duplicated in inverted orientation (psbI, trnS-GCU, trnT-GGU and trnI-CAU). Conversely, the ndh genes were represented only by truncated remnants (partial ndhB and ndhK, plus short traces of ndhC, ndhD and ndhH), consistent with the loss of the plastid NDH complex in Pinaceae^52^.

The mitochondrial assembly comprised five contigs totalling 4,926,664 bp, ranging from 26,240 to 1,789,994 bp, with a contig N50 of 1,371,201 bp and a GC content of 41.80%. One contig (ctg000002c, 1,371,201 bp) was circularized; the other four remained linear. The four largest contigs had homogeneous coverage (60–65×), about 175-fold lower than the plastome. The smallest contig (ctg000004l) had lower coverage (42×) and no detectable genes. The total assembled length is about 42% of the size estimated at 11.7 Mbp for the Siberian larch mitogenome, which was assembled into nine contigs^53^. This suggests that the present assembly captures only part of the *L. decidua* mitogenome, representing a first draft representation of the mitochondrial genome. The annotation detected 33 mitochondrial protein-coding genes, 12 tRNA genes and the rrn5, rrn18 and rrn26 rRNA genes. The protein-coding genes were:

- atp1, atp4, atp6, atp8 and atp9;
- ccmC, ccmFc and cob;
- cox1, cox2 and cox3;
- nad1, nad2, nad3, nad4, nad4L, nad5, nad6, nad7 and nad9;
- rpl2, rpl5 and rpl16;
- rps2, rps3, rps4, rps7, rps10, rps12, rps13 and rps19;
- sdh3 and sdh4.

Sixteen of these genes were recovered as near-complete open reading frames (≥95% coverage of the reference): atp1, atp4, atp6, atp8, nad3, nad4L, nad6, nad9, rpl16, rps2, rps3, rps4, rps10, rps12, rps13 and rps19. The others were detected as partial exons dispersed across contigs. Several genes (e.g., cox1, nad5, nad7, rpl2 and rps19) occurred in multiple partial copies on different contigs. These patterns are consistent with the extensive intron expansion, trans-splicing and repeat-mediated duplication typical of conifer mitogenomes, as well as the limited sensitivity of single-reference annotation. Finally, exact 31-mer matches to the plastome covered 24.1 kb (0.49%) of the mitochondrial assembly, almost entirely on ctg000001l (12 tracts ≥500 bp, longest 1,575 bp). This indicates the presence of plastid-derived (MTPT) sequences and provides a lower-bound estimate of plastid DNA transfer into the mitogenome.

### Repeat annotation

The *de novo* library comprised 1,659 consensus families, of which 1,003 (60.5%) could not be classified. RepeatMasker masked 74.54% of the genome: retroelements accounted for 47.06% (LTR elements 42.11%, including Gypsy 27.38% and Copia 13.93%; LINEs 4.77%), DNA transposons for 2.99%, rolling-circle elements for 0.97% and unclassified interspersed repeats for 22.77%. A previous read-clustering analysis of low-coverage short reads from another *L. decidua* individual estimated the repetitive fraction at 69.0%, with Ty3-gypsy elements more abundant than Ty1-copia elements, as here; that approach considers only highly similar repeats and therefore tends to underestimate the repeat content^8^.

### Gene annotation

Overall alignment rates of the RNA-seq runs (reads aligned at least once, including multi-mapping reads) ranged from 67.2% to 89.6% (median 86.4%): 67.2–89.6% for the 12 *L. decidua* runs (median 87.1%) and 73.5–87.8% for the 17 runs from other *Larix* species (median 85.3%; Supplementary Table 1).

BRAKER3 predicted 41,713 genes (50,404 transcripts, 1.21 per gene) with a BUSCO completeness of 91.7%, 3.1 points below that of the assembly (Table 4). Statistics below refer to the longest isoform of each gene. Genes had on average 3.9 coding exons, a mean CDS length of 1,093 bp (total 45.6 Mb, 0.4% of the assembly) and introns averaging 7,732 bp (longest: 495,340 bp), so that genes covered 8.9% of the assembly. Nearly all models were complete (41,707 with a start codon, 41,710 with a stop codon), and 13,862 genes (33.2%) were single-exon.

**Table 4.** Metrics of the BRAKER3 gene annotation of *Larix decidua*. Longest isoform of each of the 41,713 genes; AGAT v1.4.0, genome length 11,004,606,448 bp. UTRs were not predicted (BRAKER3 run with UTR prediction off), so exons correspond to coding exons.

| **Genomic feature** | **Count** | **Mean length (bp)** | **Min length (bp)** | **Max length (bp)** | **Genome coverage (%)** |
|---|---|---|---|---|---|
| **Gene / mRNA** | 41,713 | 23,448 | 37 | 766,983 | 8.9 |
| **Exons (= CDS pieces)** | 162,309 | 281 | 1 | 10,753 | 0.4 |
| **CDS (per mRNA)** | 41,713 | 1,093 | — | 15,543 | 0.4 |
| **Introns** | 120,596 | 7,732 | 20 | 495,340 | 8.5 |
| **Single-exon genes** | 13,862 (33.2%) | — | — | — | — |
| **Coding exons per mRNA** | 3.9 | — | — | — | — |
| **Genes with start / stop codon** | 41,707 / 41,710 | — | — | — | — |

BUSCO completeness (embryophyta_odb12, n = 2,026) was 91.7% for the predicted proteome (84.1% single-copy, 7.6% duplicated, 2.7% fragmented, 5.7% missing), close to the 94.8% obtained for the assembly in genome mode (87.6% single-copy, 7.3% duplicated, 1.4% fragmented, 3.8% missing). Including all isoforms gave 91.9% complete but 27.2% duplicated BUSCOs. The preliminary Helixer annotation (70,203 gene models, mean intron length within coding regions of 1,032 bp, longest 53,270 bp) was much less consistent with the assembly: only 34.3% of the 2,026 BUSCOs were complete (27.2% fragmented, 38.5% missing), and it was not used further (the predictions are provided in the repository, Table 1).

Among the 41,713 genes, 34,869 (83.6%) had no CDS base in an annotated repeat, whereas 1,303 (3.1%) had at least 50% of their CDS within repeats (5.7% of single-exon genes versus 1.8% of multi-exon genes) and 909 (2.2%) at least 80% (list provided in the repository, Table 1). Of the 120,582 unique introns, 112,853 (93.6%) matched an RNA-seq intron hint and 99.8% matched an RNA-seq or protein hint. RNA-seq support was 99.7% for introns of at least 10 kb (n = 22,891), 99.2% for at least 50 kb (n = 4,801), 95.6% for at least 100 kb (n = 725) and 84.2% for at least 200 kb (n = 183). The 28 introns of at least 200 kb without any support ranged from 335.7 to 495.3 kb (list provided in the repository, Table 1). Introns of at least 10 kb, which are frequent here, have also been reported in other conifer genomes^10^.

### Functional annotation

Of the 50,404 transcripts, 44,344 (88.0%) received at least one functional annotation, corresponding to 36,157 of the 41,713 genes (86.7%; Table 5). DIAMOND found at least one Swiss-Prot hit for 39,110 proteins (77.6%) and InterProScan matched at least one signature for 47,906 of the 48,635 unique sequences analysed (95.0%). eggNOG-mapper assigned a description to 41,951 transcripts (83.2%), 26,523 (52.6%) had a Swiss-Prot hit passing our thresholds (e-value ≤ 1e-10, at least 50% coverage of both query and subject), 42,266 (83.9%) matched at least one InterPro entry, and 42,498 (84.3%) contained a Pfam domain. GO terms (eggNOG-mapper and InterProScan) were assigned to 37,659 transcripts (74.7%; 12,060 distinct terms), EC numbers to 11,579 (23.0%) and KEGG orthologs to 23,419 (46.5%). The product name came from Swiss-Prot for 26,523 transcripts (52.6%), from eggNOG-mapper for 16,115 (32.0%) and from InterPro for 1,639 (3.3%); the remaining 6,127 transcripts (12.2%) were labelled “hypothetical protein”. At the gene level, 30,522 genes (73.2%) had at least one GO term, 9,306 (22.3%) an EC number and 18,983 (45.5%) a KEGG ortholog. Annotations were transferred by sequence similarity and domain content and were not experimentally validated.

**Table 5.** Summary of the functional annotation of *Larix decidua*. Transcripts: all 50,404 isoforms of the 41,713 genes; a gene is counted as annotated when at least one of its transcripts is. GO terms combine those of eggNOG-mapper (experimentally supported annotations only) and of InterProScan (InterPro-to-GO mapping); 12,060 distinct GO terms.

| **Annotation** | **Transcripts** | **% of transcripts** | **Genes** | **% of genes** |
|---|---|---|---|---|
| **At least one annotation** | 44,344 | 88.0 | 36,157 | 86.7 |
| **eggNOG-mapper description** | 41,951 | 83.2 | — | — |
| **Swiss-Prot hit passing thresholds** | 26,523 | 52.6 | — | — |
| **InterPro entry** | 42,266 | 83.9 | — | — |
| **Pfam domain** | 42,498 | 84.3 | — | — |
| **GO term** | 37,659 | 74.7 | 30,522 | 73.2 |
| **EC number** | 11,579 | 23.0 | 9,306 | 22.3 |
| **KEGG ortholog** | 23,419 | 46.5 | 18,983 | 45.5 |
| **"Hypothetical protein"** | 6,127 | 12.2 | — | — |

## Data Availability

The PacBio HiFi reads, the nuclear and organelle genome assemblies^49,50^ are available at the European Nucleotide Archive under the study accession PRJEB131294, and at recherche.data.gouv.fr (https://doi.org/10.57745/MTCJXD). The repeat library and annotation, the gene and functional annotations and the quality-control tables^51^ are available at recherche.data.gouv.fr (https://doi.org/10.57745/MTCJXD); annotation version v1). The RNA-seq runs used as evidence are public and listed in Supplementary Table 1, and the *Pinus longaeva* protein set is available from NCBI (GCA_056508025.1)^30^. The authors used Claude (Anthropic) solely to assist with drafting code and editing manuscript text for grammar, spelling, and style. It was not used for data analysis, figure generation, or table creation. All AI-assisted code and text were independently verified and edited by the authors, who assume full responsibility for the published work.

## Code Availability

The genome was assembled with the Genoscope GALOP workflow (https://workflowhub.eu/workflows/1200). The custom Python scripts used for the functional-annotation merge, the annotation statistics, the gene distribution analyses and Figure 1 (Python 3.6, standard library only) are available at recherche.data.gouv.fr (https://doi.org/10.57745/MTCJXD). Versions and main parameters of all software are given in the Methods; no restriction applies to the access to the code.

## Author Contributions

DDH and PFR conceived the project. VB and LP selected the focus individual and performed the field collection. AB, ILC, YE generated the sequencing data, from DNA extraction and purification to sequencing data quality controls. BI, FG and JMA performed genome assembly, DDH performed annotation and analyses. AC submitted data in public repository. DDH and PFR wrote the original manuscript, and all authors revised and edited it.

## Competing Interests

The authors declare no competing interests.

## Acknowledgements

We are grateful to CEA-IbFJ-Genoscope for providing sequencing, bioinformatics and storage facilities, and to the genotoul bioinformatics platform Toulouse Occitanie (Bioinfo Genotoul, https://doi.org/10.15454/1.5572369328961167E12) for providing computing and storage resources.

## Funding

The long-reads genomic data generation was funded through INRAE internal fundings.

## Notes

https://doi.org/10.57745/MTCJXD

### Competing Interest Statement

The authors have declared no competing interest.

## References

1. Da Ronch F, Caudullo G, Tinner W, de Rigo D. Larix decidua and other larches in Europe: distribution, habitat, usage and threats. Eur. atlas for forest tree species 108–110 (2016).

2. Kuzmin DA et al. Stepwise large genome assembly approach: a case of Siberian larch (Larix sibirica Ledeb). BMC Bioinformatics 20, 37 (2019). 10.1186/s12859-018-2570-y

3. Bondar et al. Annotation of Siberian larch (Larix sibirica Ledeb.) nuclear genome—one of the most cold-resistant tree species in the only deciduous genus in Pinaceae. Plants 11, 2062 (2022).

4. Sun et al. The Larix kaempferi genome reveals new insights into wood properties. J. Integr. Plant Biol. 64, 1364–1373 (2022). 10.1111/jipb.13265

5. Shirasawa K et al. Haplotype-resolved de novo genome assemblies of four coniferous tree species. J. For. Res. 29, 151–157 (2024).

6. Wagner et al. Two highly informative dinucleotide SSR multiplexes for the conifer Larix decidua (European larch). Mol. Ecol. Resour. (2012).

7. Dostálek J, Frantík T, Pospíšková M, Křížová M. Population genetic structure and delineation of conservation units in European larch (Larix decidua Mill.) across its native range. Flora 246, 26–32 (2018).

8. Heitkam T et al. Comparative repeat profiling of two closely related conifers (Larix decidua and Larix kaempferi) reveals high genome similarity with only few fast-evolving satellite DNAs. Front. Genet. 12, 683668 (2021). 10.3389/fgene.2021.683668

9. Wu CS, Wang YN, Hsu CY, Lin CP, Chaw SM. Loss of different inverted repeat copies from the chloroplast genomes of Pinaceae and cupressophytes and influence of heterotachy on the evaluation of gymnosperm phylogeny. Genome Biol. Evol. 3, 1284–1295 (2011).

10. Nystedt B et al. The Norway spruce genome sequence and conifer genome evolution. Nature 497, 579–584 (2013). 10.1038/nature12211

11. Stevens KA et al. Sequence of the sugar pine megagenome. Genetics 204, 1613–1626 (2016). 10.1534/genetics.116.193227

12. Genoscope. GALOP assembly workflow. WorkflowHub (2025). https://workflowhub.eu/workflows/1200

13. Cheng H, Concepcion GT, Feng X, Zhang H, Li HH. Haplotype-resolved de novo assembly using phased assembly graphs with hifiasm. Nat. Methods 18, 170–175 (2021).

14. Istace B, Aury J-M. Petra: Predicted protein-enabled Taxonomic Rank Assignment. WorkflowHub (2026). 10.48546/WORKFLOWHUB.WORKFLOW.2376.1.

15. Guan D et al. Identifying and removing haplotypic duplication in primary genome assemblies. Bioinformatics 36, 2896–2898 (2020).

16. Manni et al. BUSCO update: novel and streamlined workflows along with broader and deeper phylogenetic coverage for scoring of eukaryotic, prokaryotic, and viral genomes. Mol. Biol. Evol. (2021). 10.1093/molbev/msab199

17. Li H. Protein-to-genome alignment with miniprot. Bioinformatics (2023). 10.1093/bioinformatics/btad014

18. Rhie A, Walenz BP, Koren S, Phillippy AM. Merqury: reference-free quality, completeness, and phasing assessment for genome assemblies. Genome Biol. 21, 245 (2020). 10.1186/s13059-020-02134-9

19. Mapleson D, Garcia Accinelli G, Kettleborough G, Wright J, Clavijo BJ. KAT: a K-mer analysis toolkit to quality control NGS datasets and genome assemblies. Bioinformatics 33, 574–576 (2017). 10.1093/bioinformatics/btw663

20. Lin Y et al. quarTeT: a telomere-to-telomere toolkit for gap-free genome assembly and centromeric repeat identification. Hortic. Res. 10, uhad127 (2023).

21. Zhou C, Brown M, Blaxter M, Darwin Tree of Life Project Consortium, McCarthy SA, Durbin RO. Oatk: a de novo assembly tool for complex plant organelle genomes. Genome Biol. 26, 235 (2025).

22. Tillich M et al. GeSeq—versatile and accurate annotation of organelle genomes. Nucleic Acids Res. 45, W6–W11 (2017).

23. Kent WJ. BLAT—the BLAST-like alignment tool. Genome Res. 12, 656–664 (2002).

24. Laslett D, Canback B. ARAGORN, a program to detect tRNA genes and tmRNA genes in nucleotide sequences. Nucleic Acids Res. 32, 11–16 (2004).

25. Chan PP, Lin BY, Mak AJ, Lowe TM. tRNAscan-SE 2.0: improved detection and functional classification of transfer RNA genes. Nucleic Acids Res. 49, 9077–9096 (2021).

26. Flynn et al. RepeatModeler2 for automated genomic discovery of transposable element families. Proc. Natl Acad. Sci. USA (2020). 10.1073/pnas.1921046117

27. Gremme et al. GenomeTools: a comprehensive software library for efficient processing of structured genome annotations. IEEE/ACM Trans. Comput. Biol. Bioinform. (2013). 10.1109/tcbb.2013.68

28. Ou S, Jiang NL. LTR_retriever: a highly accurate and sensitive program for identification of long terminal repeat retrotransposons. Plant Physiol. (2018). 10.1104/pp.17.01310

29. Smit AF, Hubley R, Green P. RepeatMasker Open-4.0. http://www.repeatmasker.org (2013–2015).

30. Vaughn Jordan Foundation. Pinus longaeva isolate BCP1, assembly BCP1.0 and annotation (GCA_056508025.1). NCBI Datasets (2026). https://www.ncbi.nlm.nih.gov/datasets/genome/GCA_056508025.1/

31. O’Leary NA et al. Exploring and retrieving sequence and metadata for species across the tree of life with NCBI Datasets. Sci. Data (2024). 10.1038/s41597-024-03571-y

32. Dun HF, Hung TH, Green S, MacKay JJ. Comparative transcriptomic responses of European and Japanese larches to infection by Phytophthora ramorum. BMC Plant Biol. 22, 480 (2022).

33. Kim et al. Graph-based genome alignment and genotyping with HISAT2 and HISAT-genotype. Nat. Biotechnol. (2019). 10.1038/s41587-019-0201-4

34. Danecek P et al. Twelve years of SAMtools and BCFtools. GigaScience (2021). 10.1093/gigascience/giab008

35. Holst F et al. Helixer: ab initio prediction of primary eukaryotic gene models combining deep learning and a hidden Markov model. Nat. Methods 23, 732–739 (2026).

36. Gabriel L et al. BRAKER3: Fully automated genome annotation using RNA-seq and protein evidence with GeneMark-ETP, AUGUSTUS, and TSEBRA. Genome Res. 34, 769–777 (2024).

37. Kovaka S et al. Transcriptome assembly from long-read RNA-seq alignments with StringTie2. Genome Biol. 20, 278 (2019).

38. Brůna T et al. GeneMark-EP+: eukaryotic gene prediction with self-training in the space of genes and proteins. NAR Genom. Bioinform. (2020). 10.1093/nargab/lqaa026

39. Brůna T et al. GeneMark-ETP significantly improves the accuracy of automatic annotation of large eukaryotic genomes. Genome Res. (2024). 10.1101/gr.278373.123

40. Stanke M et al. AUGUSTUS: ab initio prediction of alternative transcripts. Nucleic Acids Res. (2006). 10.1093/nar/gkl200

41. Gabriel L et al. TSEBRA: transcript selector for BRAKER. BMC Bioinformatics (2021). 10.1186/s12859-021-04482-0

42. UniProt Consortium. UniProt: the Universal Protein Knowledgebase in 2025. Nucleic Acids Res. 53, D609–D617 (2025). 10.1093/nar/gkae1010

43. Buchfink G et al. Sensitive protein alignments at tree-of-life scale using DIAMOND. Nat. Methods (2021). 10.1038/s41592-021-01101-x

44. Cantalapiedra CP et al. eggNOG-mapper v2: functional annotation, orthology assignments, and domain prediction at the metagenomic scale. Mol. Biol. Evol. (2021). 10.1093/molbev/msab293

45. Huerta-Cepas J et al. eggNOG 5.0: a hierarchical, functionally and phylogenetically annotated orthology resource based on 5090 organisms and 2502 viruses. Nucleic Acids Res. (2019). 10.1093/nar/gky1085

46. Jones P et al. InterProScan 5: genome-scale protein function classification. Bioinformatics (2014). 10.1093/bioinformatics/btu031

47. Paysan-Lafosse T et al. InterPro in 2022. Nucleic Acids Res. 51, D418–D427 (2023). 10.1093/nar/gkac993

48. Dainat J. AGAT: Another Gff Analysis Toolkit to handle annotations in any GTF/GFF format. GitHub. https://github.com/NBISweden/AGAT

49. Hinsinger DD et al. Larix decidua individual F118-85-38, PacBio HiFi sequencing reads. European Nucleotide Archive (accessed [date]). https://identifiers.org/ena.embl:[ACCESSION]

50. Hinsinger DD et al. Larix decidua individual F118-85-38, genome assembly. European Nucleotide Archive (accessed [date]). https://identifiers.org/ena.embl:[ACCESSION]

51. Hinsinger DD et al. Genome annotation and quality-control tables of Larix decidua. (repository/DOI needed) (year [to fill]).

52. Braukmann TW, Kuzmina M, Stefanović S. Loss of all plastid ndh genes in Gnetales and conifers: extent and evolutionary significance for the seed plant phylogeny. Curr. Genet. 55, 323–337 (2009).

53. Putintseva YA et al. Siberian larch (Larix sibirica Ledeb.) mitochondrial genome assembled using both short and long nucleotide sequence reads is currently the largest known mitogenome. BMC Genomics 21, 654 (2020). 10.1186/s12864-020-07061-4

